# Probabilistic inference of high-magnification single-cell images for liquid biopsy microscopy with generative conditional flow matching

**DOI:** 10.64898/2026.12.17.775012

**Authors:** Ali Fardisi, Ahmed H. Saadawy, Dean Tessone, Stephanie N. Shishido, Amin Naghdloo, Mehrnegar Aminy, Peter Kuhn, Assad A. Oberai

## Abstract

**MOTIVATION:** Cell-based liquid biopsies enable the study of diverse circulating tumor cells and associated circulating tumor microenvironment cells and particles, providing a minimally-invasive repeatable window into the tumor. Most enrichment-based (e.g., CellSearch) and enrichment-free cellular liquid biopsies rely on immunofluorescence microscopy as a first important step to guide downstream single-cell characterization. Deployment of these assays typically prioritizes throughput, reproducibility and scalability, which often necessitates image acquisition using optical settings that are sub-optimal for resolving complex cellular morphologies and marker localization. This trade-off constrains biological interpretation. Here, we present a framework for probabilistic inference of human-customized (HC) single-cell microscopy images from high-throughput (HT) inputs using conditional flow matching. The approach models a distribution over plausible high-magnification HC realizations of a single cell, conditioned on its lower-magnification HT image, enabling uncertainty-aware analysis. We show that the method produces visually and quantitatively consistent images relative to HC references and improves estimation of single-cell features, including cell morphology and cell-cell contact.

**SUMMARY:** High-throughput immunofluorescence imaging enables scalable analysis of rare circulating cells but lacks the spatial detail and operator-optimized acquisition of human-customized high-magnification imaging. We developed MagnifAI, a conditional flow matching framework that learns from paired images to generate a distribution of plausible human-customized images from each high-throughput input. Across a heterogeneous held-out test set, inferred images more closely matched true human-customized images than the original inputs according to mean squared error, structural similarity, peak signal-to-noise ratio, and distributional measures. They also improved cell-segmentation agreement and enabled contact classification with high accuracy. Variability among generated samples localized less reliable regions and correlated strongly with reconstruction error. These results establish probabilistic image inference as a promising approach for extending detailed cellular analysis to high-throughput and archived microscopy datasets when direct high-magnification re-imaging is impractical or infeasible.

## INTRODUCTION

Liquid biopsy analysis of peripheral blood offers a minimally invasive approach for characterizing cancer and enables repeated, longitudinal sampling that solid tissue biopsy cannot readily support^1–3^. Circulating tumor cells (CTCs) provide an intact-cell window into tumor biology, while other rare cellular events in blood, including circulating endothelial cells, megakaryocytes, CTC clusters, and CTC-immune cell clusters, may capture complementary features of vascular injury, hematopoietic response, metastatic dissemination, and tumor-host interaction^4–7^. Enrichment-free cell-based liquid biopsy platforms survey nucleated blood cells by multi-channel immunofluorescence rather than relying on marker-based enrichment, such as EpCAM capture, allowing recovery of morphologically and phenotypically diverse rare cell populations that enrichment-based methods may miss^8–10^. This breadth, however, creates a central analytical challenge: enrichment-free platforms must identify exceedingly rare candidate events among millions of cells per sample while preserving the cellular detail needed to characterize them. This tradeoff motivates the imaging strategy described below.

To address this tradeoff, enrichment-free platforms commonly use a two-tiered imaging strategy, referred to here as high-throughput (HT) and human-customized (HC) imaging. In the HT tier, each slide is scanned at low magnification using fixed, uniform exposure settings optimized for consistent whole-slide acquisition. These images are then processed by automated or semi-automated detection workflows to flag candidate rare-cell events from the full nucleated cell population, often comprising millions of cells per sample^9–12^. Because HT imaging must survey the entire sample at a scale compatible with clinical and translational workflows, it prioritizes speed, consistency, and coverage over sub-cellular spatial resolution and per-cell optimization. Candidate events identified during HT imaging are subsequently revisited in the HC tier and re-imaged at higher magnification, with focus and exposure manually optimized for each cell by a trained operator, producing images with greater spatial detail for downstream review and phenotypic characterization^9,11^. Thus, in this study, HT imaging refers to fixed-exposure, low-magnification whole-slide imaging used for rare-event detection, whereas HC imaging refers to operator-optimized, high-magnification imaging of selected candidate cells used for detailed phenotypic assessment.

Although HT imaging is well suited for detecting and enumerating rare events across an entire sample, its lower spatial resolution and fixed exposure settings can obscure features that are central to downstream biological interpretation, including subcellular marker localization, precise cell boundaries, nuclear-cytoplasmic relationships, and physical contact between neighboring cells^9–11,13^. HC imaging addresses these limitations by revisiting selected candidate events at higher magnification with operator-optimized focus and exposure, but this process does not scale to the full nucleated cell population of a sample and is therefore restricted to the relatively small subset of events flagged during HT screening. This creates a practical bottleneck: only cells selected during the initial HT review can be re-imaged at HC, exhaustive HC imaging of an entire sample is precluded by instrument-time and throughput constraints, and archived samples lacking HC acquisition cannot be revisited if the physical slide is no longer available or no longer suitable for imaging. Computational image restoration and image-to-image prediction approaches have shown that microscopy images acquired under constrained conditions can, when appropriately trained and validated, be used to infer higher-information image representations. A method capable of generating validated HC images directly from existing HT images could therefore extend higher-resolution phenotypic assessment to a much larger fraction of the HT dataset, including archived samples for which physical re-imaging is not possible.

As described above, HC images differ from their HT counterparts in two important ways. First, HC images are acquired at four times higher magnification. Consequently, cellular features that are visible in HC images may be obscured in HT images. Second, while HT images are acquired using uniform imaging settings, the settings for HC images are selected by the operator based on the intended objective and can vary from one image to another. For both reasons, a single HT image may be consistent with multiple HC images. Thus, the mapping from HT to HC images is inherently one-to-many. Accordingly, the appropriate mathematical formulation is to generate multiple HC images conditioned on a given HT image. In probabilistic terms, our goal is to generate samples from the conditional distribution p(HC|HT).

Several generative modeling approaches can be used to learn conditional distributions, including conditional variational autoencoders^14^ (cVAEs), conditional generative adversarial networks^15,16^ (cGANs), conditional diffusion models^17–20^ (CDiff), and conditional flow matching^21,22^ (CFM). cVAEs learn a probabilistic latent representation conditioned on the input image and are relatively simple to train and sample from; however, their reliance on a constrained latent distribution and likelihood-based objectives can produce overly smooth images and limit their ability to capture fine-scale cellular features. cGANs can generate sharp, high-resolution images by training a generator against a discriminator, but adversarial training can be unstable and may suffer from mode collapse, which is particularly undesirable when the goal is to represent multiple plausible HC images associated with a single HT image. Conditional diffusion models provide excellent sample quality and can represent complex, multimodal conditional distributions, but generation typically requires many sequential denoising steps, making sampling computationally expensive. CFM models also learn complex conditional distributions but do so by learning a continuous flow that transports samples from a simple reference distribution to the target distribution. They offer stable training and can generate samples using substantially fewer integration steps than diffusion models, while retaining the ability to represent diverse, high-quality outputs. These properties make CFM particularly well suited to our problem.

CFM has recently emerged as a promising framework for generative modeling in biomedical imaging. In medical imaging, CFM has been applied to image synthesis, reconstruction, and probabilistic segmentation. For example, FlowSDF uses image-conditioned flow matching to generate distributions of plausible segmentation masks, demonstrating the ability of CFM to represent uncertainty in image-derived predictions^23^. More recently, flow matching has been extended to microscopy. MicroFM uses a physics-guided flow-matching framework to reconstruct high-resolution isotropic volumes from anisotropic fluorescence microscopy images, demonstrating its ability to recover fine-scale structures that are degraded during image acquisition^24^. Similarly, HazeMatching uses guided conditional flow matching to transform widefield microscopy images into confocal-like images and, importantly, generates multiple plausible reconstructions rather than a single deterministic prediction^25^. Flow matching has also been applied directly to images of individual cells. CellFlux models the transformation of cellular morphology in response to chemical and genetic perturbations and generates distributions of cellular images corresponding to different perturbation states^26^. Together, these studies demonstrate the potential of flow matching for conditional generation across medical, fluorescence microscopy, and cellular imaging applications. However, previous work applying CFM to immunofluorescence microscopy of individual cells in blood and its use for transforming high-throughput images of blood cells into distributions of plausible high-resolution immunofluorescence images remains largely unexplored.

In this work, we present MagnifAI. We collect paired HT and HC images, treat them as samples from a joint distribution, and construct a conditional flow algorithm to generate samples from the conditional distribution p(HC|HT). The algorithm learns a velocity field that transports samples from a simple source distribution, an uncorrelated Gaussian distribution in our case, to the conditional target distribution through the integration of a system of ordinary differential equations (ODEs). We evaluate the performance of the learned velocity field by measuring both the quality of the generated images and how closely their distribution matches the true distribution of HC images. Finally, we use the generated images to perform several downstream tasks, including quantifying cell morphology and determining whether neighboring cells are in contact.

## RESULTS

### Generation of Training Data

Peripheral blood samples were collected from patients with ovarian, breast, bladder, head and neck, lung, colorectal, pancreatic, and prostate cancer, as well as osteosarcoma, multiple myeloma, retinoblastoma, uveal melanoma, and upper tract urothelial carcinoma. Samples from patients with leptomeningeal disease secondary to breast cancer^27^, post-acute COVID-19 syndrome^28^, or myocardial infarction^29^, and healthy donor samples, including one spiked with MDA-MB-231 breast cancer cells, were also included. Imaging data from a total of 999 samples across 798 individuals over eight years were utilized in this study. Two of these samples were tissue touch preparations rather than peripheral blood (STAR Methods). The nucleated cell fraction was isolated using a standard centrifugation protocol as previously described, plated onto glass slides, and subjected to a four-channel immunofluorescence assay comprising DAPI (nuclear DNA), pan-cytokeratin (epithelial markers), vimentin (mesenchymal markers), and a combined CD45/CD31 channel (leukocyte and endothelial markers)^13,30,31^. Slides were initially scanned at 100× magnification to generate whole-slide images. During low-magnification acquisition, focus and exposure parameters were determined using an automated procedure applied at predefined locations across the slide and interpolated globally. Images obtained from this procedure are referred to as high throughput (HT) images. Candidate rare cells were identified from the HT images using established rare-event screening workflows^8,32^. Coordinates of these candidate events were then used to guide targeted re-imaging at 400× magnification. High-magnification images were acquired manually, with operator-adjusted focus and exposure settings for each event and are therefore referred to as human customized (HC) images. Paired HT and HC image patches corresponding to the same spatial coordinates were extracted and curated, yielding 25,000 image pairs: 24,000 for training and 1,000 held out for testing, of which 659 were retained after quality filtering (STAR Methods).

### Training of the Conditional Flow Matching Algorithm

Conditional flow matching (CFM) is a generative framework that learns to sample from a target conditional distribution using samples from the corresponding joint distribution during training. In our application, this framework was used to infer plausible HC images conditioned on a given HT image.

During inference, samples are initially drawn from a Gaussian distribution and used as the initial states of a system of first-order ordinary differential equations (ODEs). The right-hand side of the ODE defines the velocity field, which is approximated by a neural network. The velocity field is trained so that, at the optimum, the final states follow the target conditional distribution.

The inputs to the velocity network consist of an image with the same dimensions as the target image, another image with the same dimension as the conditional image, together with a scalar pseudo-time. The network outputs a velocity image with the same dimensions as the target image. In our application, the velocity field is parameterized by a U-Net architecture with multiple residual connections. The network is trained using paired HT and HC images with a simple regression loss.

### Training of a Deterministic Baseline

To test whether a generative model is needed, we also trained a deterministic baseline. This network has the same architecture as the velocity network and was trained on the same image pairs, but it predicts the HC image directly from the HT image by minimizing the mean squared error between its prediction and the true HC image (STAR Methods). Unlike the CFM model, it returns a single image for each HT image rather than a distribution of plausible HC images.

### Conditional Flow Matching Successfully Transforms High Throughput Images to Human Customized Images

For each HT image in the test dataset, 100 inferred HC images were generated using the CFM algorithm, and their pixel-wise mean, their medoid, and the pixel-wise medoid-centered root mean square deviation (MC-RMSD; described below) were computed. The medoid image was defined as the generated image with the smallest sum of squared distances to all other generated images (Equation 5), which is equivalently the generated image closest to the pixel-wise mean, and was considered the most representative sample from the inferred conditional distribution.

For two representative samples from the test set, Figure 1 shows the HT and HC images together with the inferred medoid, mean, and MC-RMSD images. Rows 1–4 correspond to the individual immunofluorescence channels, whereas Row 5 shows the composite RGB image formed by combining all four channels. The MC-RMSD image in Row 5 is the average of the MC-RMSD maps of the four channels. For each individual channel, as well as for the composite image, the inferred medoid closely resembles the true HC image.

**Figure 1.**
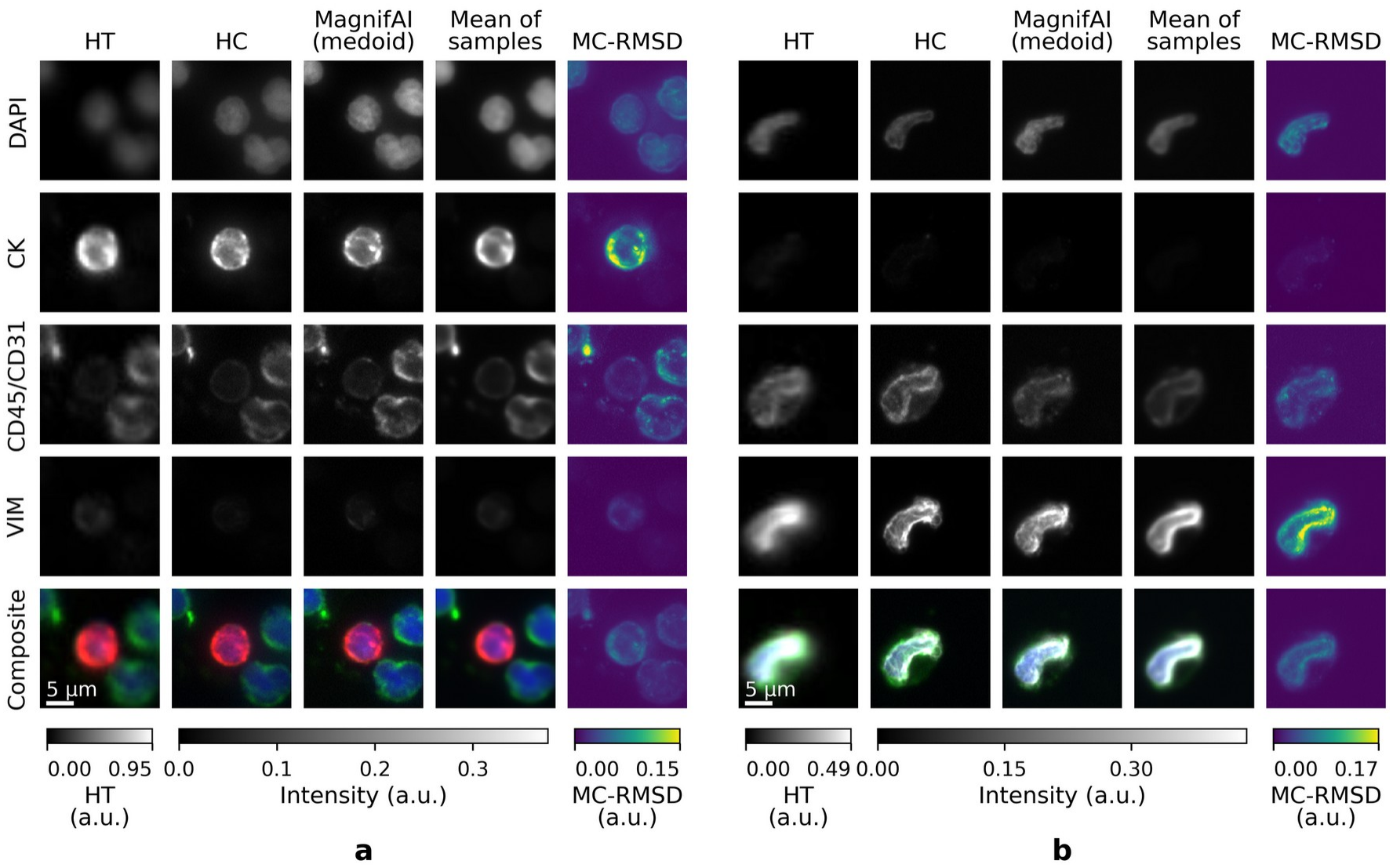
HT, HC, inferred medoid, mean, and MC-RMSD images for two cells from the test set. (a, b) Columns, left to right: HT input image (37 × 37 pixels acquired at 100×, bilinearly upsampled to 128 × 128 pixels); true HC image (400×); inferred medoid image (medoid of 100 generated samples); pixel-wise mean of the 100 generated samples; and the medoid-centered root mean square deviation (MC-RMSD) of the 100 samples. Rows 1–4: DAPI, pan-cytokeratin (CK), CD45/CD31, and vimentin (VIM); row 5: RGB composite (red, CK + VIM; green, CD45/CD31 + VIM; blue, DAPI + VIM) and the channel-averaged MC-RMSD. Intensities are normalized 16-bit values (a.u.). Display ranges (0th–99.9th percentile of each case) are shared by the HC, medoid, and mean images; the HT and MC-RMSD columns have their own ranges (colorbars); composites use the same ranges as the channel images above them. Scale bars, 5 µm.

Figure 2 shows the HT, HC, and inferred medoid composite RGB images for eight representative samples from the test dataset. These samples were selected to illustrate the diversity of the test dataset. In each case, the inferred medoid image closely resembles the corresponding HC image. These eight samples span the heterogeneity of circulating rare cells captured in the test dataset, including circulating tumor cells (CTCs) and other rare non-hematopoietic cell types such as endothelial cells, fibroblasts, megakaryocytes, and large nuclei.

**Figure 2.**
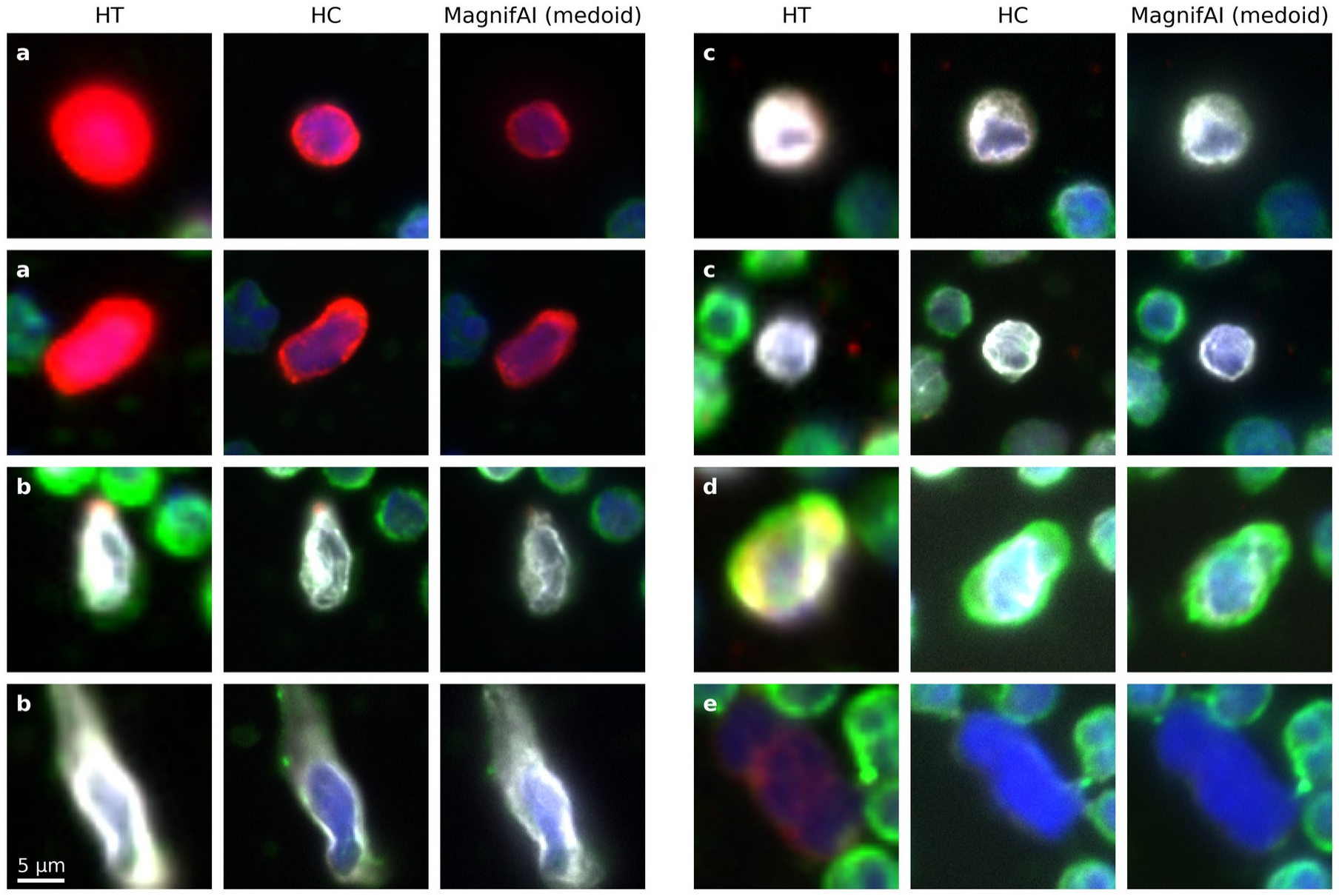
HT, HC, and inferred medoid composite RGB images for eight samples from the test set. (a) Circulating tumor cells, (b) Endothelial-like cells, (c) Fibroblast-like cells, (d) Megakaryocyte-like cells, and (e) Large nuclei. Each row of three images shows one cell: the HT input (bilinearly upsampled to 128 × 128 pixels), the true HC image, and the inferred medoid image. Composite RGB: red, CK + VIM; green, CD45/CD31 + VIM; blue, DAPI + VIM. HC and medoid images share one display range; the HT image has its own (STAR Methods). Scale bars, 5 µm.

To quantitatively evaluate the improvement in image quality from the HT images to the inferred images, the mean squared error (MSE), structural similarity index measure (SSIM), and peak signal-to-noise ratio (PSNR) were computed between the HC and inferred medoid images and between the HC and the corresponding HT images. Table 1 reports the mean and standard deviation of these metrics across the test dataset. The inferred images demonstrated substantial improvement over the original HT images across all three metrics. The deterministic baseline reached values similar to those of the inferred images. To measure fine detail, we computed the high-frequency energy ratio (HFER): the fraction of image power at spatial frequencies above those resolved by HT imaging, relative to the same fraction in the true HC image (1, HC-like detail; below 1, blurring; STAR Methods). The HFER was 0.84 for the inferred images, compared with 0.045 for the HT images and 0.004 for the deterministic baseline (Table 1; Figure S1).

**Table 1.** Image quality of HT images, the deterministic baseline, and MagnifAI relative to the true HC images.

| Metric | HT | Deterministic baseline | MagnifAI (medoid) |
|---|---|---|---|
| MSE (×10<sup>−3</sup>) | 14.7 ± 14.1 | 2.6 ± 3.4 | 2.8 ± 3.8 |
| SSIM | 0.563 ± 0.122 | 0.762 ± 0.100 | 0.732 ± 0.126 |
| PSNR (dB) | 15.83 ± 5.38 | 23.83 ± 4.15 | 23.60 ± 4.15 |
| HFER | 0.045 (0.030–0.071) | 0.004 (0.003–0.007) | 0.84 (0.57–1.33) |

MSE, SSIM, and PSNR: mean ± population standard deviation over the n = 659 test image pairs. HFER: high-frequency energy ratio (1 = HC-like fine detail), geometric mean with the per-image interquartile range in parentheses.

The distribution of the inferred images was further evaluated using the Fréchet Inception Distance ^33^ (FID), which measures the distance between two distributions in a learned feature space. Ideally, the FID would have been computed between the inferred and true conditional distributions conditioned on a given HT image. However, because only a single true HC image was available for each HT image, this conditional FID could not be estimated. Instead, the FID was computed between the true joint distribution of paired HT and HC images and the joint distribution of paired HT and inferred HC images. These were referred to as *true joint* and *inferred joint* distributions, respectively. This value was compared with the FID between the true joint distribution and a reference joint distribution consisting of paired HT and HT images. This reference was chosen because, in the absence of inferred HC images, the corresponding HT image provided the closest available approximation to the HC image. The FID between the true joint and reference joint distributions was 39.5, whereas the FID between the true joint and inferred joint distributions was 11.4, indicating that the inferred images more closely approximated the target distribution. The joint FID of the deterministic baseline was 31.0.

The probabilistic performance of the algorithm was further evaluated by computing the FID between the marginal distributions of true HC and inferred HC images and comparing it with the FID between the marginal distributions of true HC and HT images. These values were 13.1 and 99.5, respectively, demonstrating that the CFM approach shifted the marginal distribution of HT images substantially closer to that of the true HC images. The marginal FID of the deterministic baseline was 129.1.

### Inferred HC Images Yield More Accurate Cellular Shape

To evaluate the biological utility of the inferred images, their performance was assessed in a downstream cell segmentation task. Cell masks were generated from the HT images, inferred medoid images, and true HC images using a custom-trained Cellpose cyto3 model^34–36^.

Figure 3 shows representative composite RGB images with the detected cell boundaries overlaid in yellow. The selected samples illustrate the heterogeneity in cell morphology across the test dataset. These samples span circulating rare cells with diverse morphologies, including circulating tumor cells (CTCs) and other rare non-hematopoietic cell types such as endothelial cells, fibroblasts, megakaryocytes, and large nuclei. In several cases, the Cellpose model missed or merged cells in the original HT images (e.g., the upper-right and upper-left samples), whereas the inferred images yielded more complete and accurate cell boundaries.

**Figure 3.**
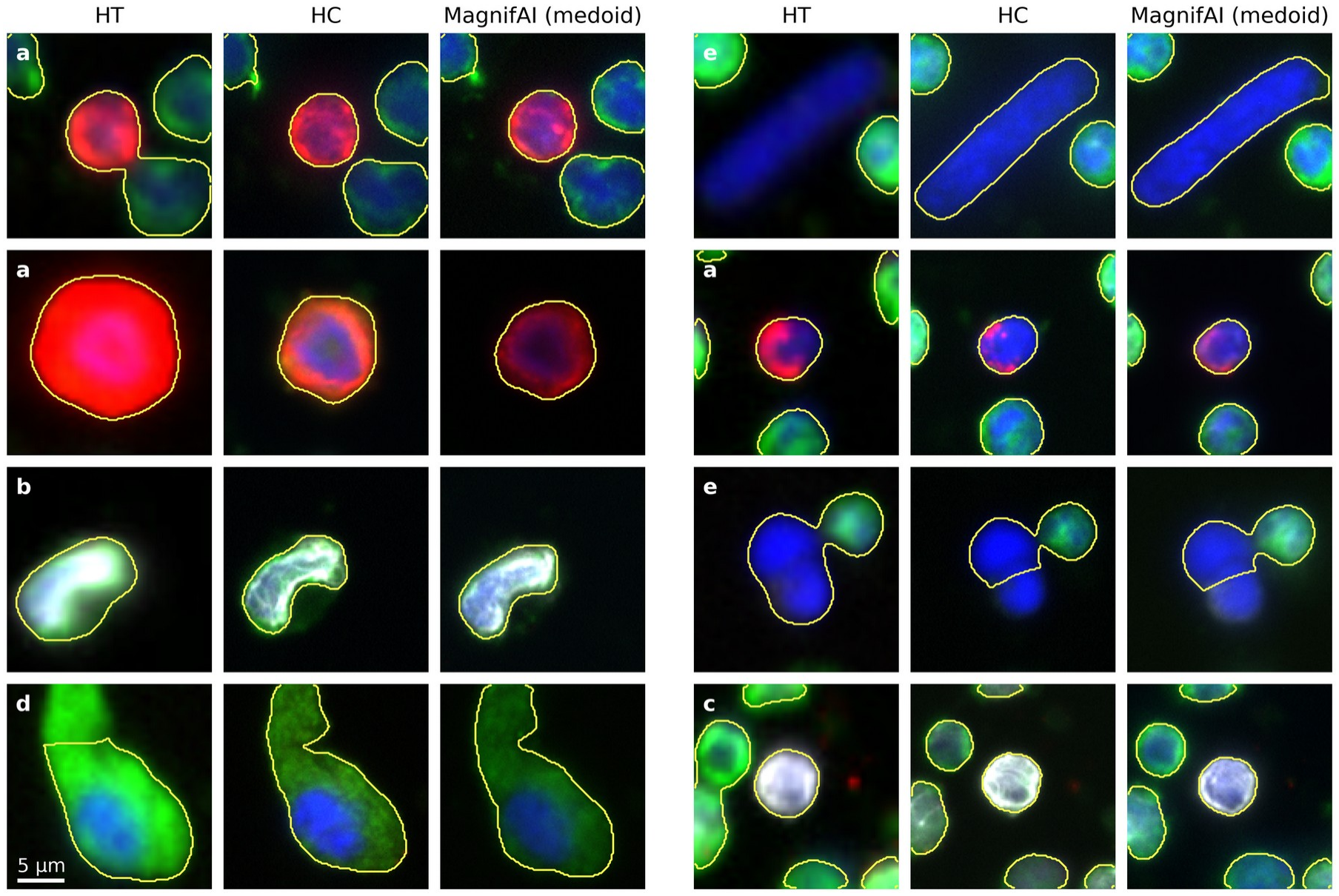
HT, HC, and inferred medoid composite RGB images along with cellular masks for eight samples from the test set. (a) Circulating tumor cells, (b) Endothelial-like cells, (c) Fibroblast-like cells, (d) Megakaryocyte-like cells, and (e) Large nuclei. Each row of three images shows one cell (HT input, true HC image, inferred medoid image), with the outline of the Cellpose mask in yellow. Composite RGB: red, CK + VIM; green, CD45/CD31 + VIM; blue, DAPI + VIM. HC and medoid images share one display range; the HT image has its own (STAR Methods). Scale bars, 5 µm.

Table 2 reports the precision, recall, and Dice similarity coefficient computed between the masks generated from the inferred images and those generated from the corresponding HC images. For comparison, the same metrics are also reported for masks generated from the corresponding HT images. The masks derived from the inferred images achieved substantially higher Dice similarity and precision than those derived from the HT images, at a small cost in recall. Masks from the HT images were larger than the corresponding HC masks in most cells (median area ratio 1.23), whereas masks from the inferred images had a median area ratio of 1.01 (Figure S2).

**Table 2.** Agreement of cell masks from HT images and MagnifAI with masks from the true HC images.

| Metric | HT | MagnifAI (medoid) |
|---|---|---|
| Dice | 0.771 ± 0.150 | 0.839 ± 0.104 |
| Precision | 0.716 ± 0.134 | 0.844 ± 0.107 |
| Recall | 0.883 ± 0.169 | 0.847 ± 0.119 |

Mean ± population standard deviation over the n = 659 test image pairs. Pixel-level comparison of the foreground masks, with the masks from the true HC images as the reference.

To compare cell shapes beyond pixel overlap, the outline of the central cell in each mask was embedded with ShapeEmbed^37^, a variational autoencoder that represents a contour by its matrix of pairwise point distances and is invariant to translation, rotation, scale, and the starting point on the contour. The model was trained only on cells segmented from the HC images of the training split (STAR Methods). For each test image, all HC cells of the test set were ranked by their embedding similarity to the predicted cell, and the rank of the image’s own HC cell was recorded (rank 1 means that the most similar HC shape is the correct one). The median rank improved from 17.3 for the HT images to 9.0 for the inferred images, and the own HC shape was among the five most similar in 43.8% of the inferred images, compared with 39.4% of the HT images (means of three training seeds).

### Inferred HC Images More Accurately Discern Cellular Contact

We leveraged data from the publicly available dataset^13^ to evaluate whether inferred HC cell images can recover contact/no-contact annotations established from true HC microscopy images. Physical contact assessment is challenging at low magnification (HT) because the relatively large point spread function and fluorescence overexposure can produce signal bleed-through between adjacent cells, creating the appearance of contact where none exists. High-magnification imaging provides improved spatial resolution and therefore serves as a more reliable reference for determining whether neighboring cells are physically interacting.

Our dataset comprised 117 image crops (128 × 128 pixels) initially classified to contain at least one pair of cells in physical contact in the HT images. Following blinded, manual review of the matched HC images by a trained biologist, 82 events were confirmed as contact-positive and 35 were determined to be contact-negative. These annotations were used as the reference set to compare the inferred medoid images against the corresponding HC images. Relative to the true HC reference, inferred HC images correctly identified 74 contact-positive and 28 contact-negative crops, yielding an overall accuracy of 87.2% (95% CI 79.9–92.1%) and a balanced accuracy of 85.1%. Sensitivity and specificity were 90.2% (95% CI 81.9–95.0%) and 80.0% (95% CI 64.1–90.0%), respectively, corresponding to 8 false-negative and 7 false-positive classifications. The inferred images also achieved a precision of 91.4% and an F1 score of 90.8%. Figure 4 shows representative examples of contact phenotypes, including CTC–immune cell (panels a–d) and LEV–immune cell (panel e) interactions, together with examples that appeared to be in contact at HT but were determined to be non-contacting in both the HC reference and inferred images (panels f–h). Across these examples, inferred images recovered boundary features and spatial separation patterns that were obscured in the low-magnification images.

**Figure 4.**
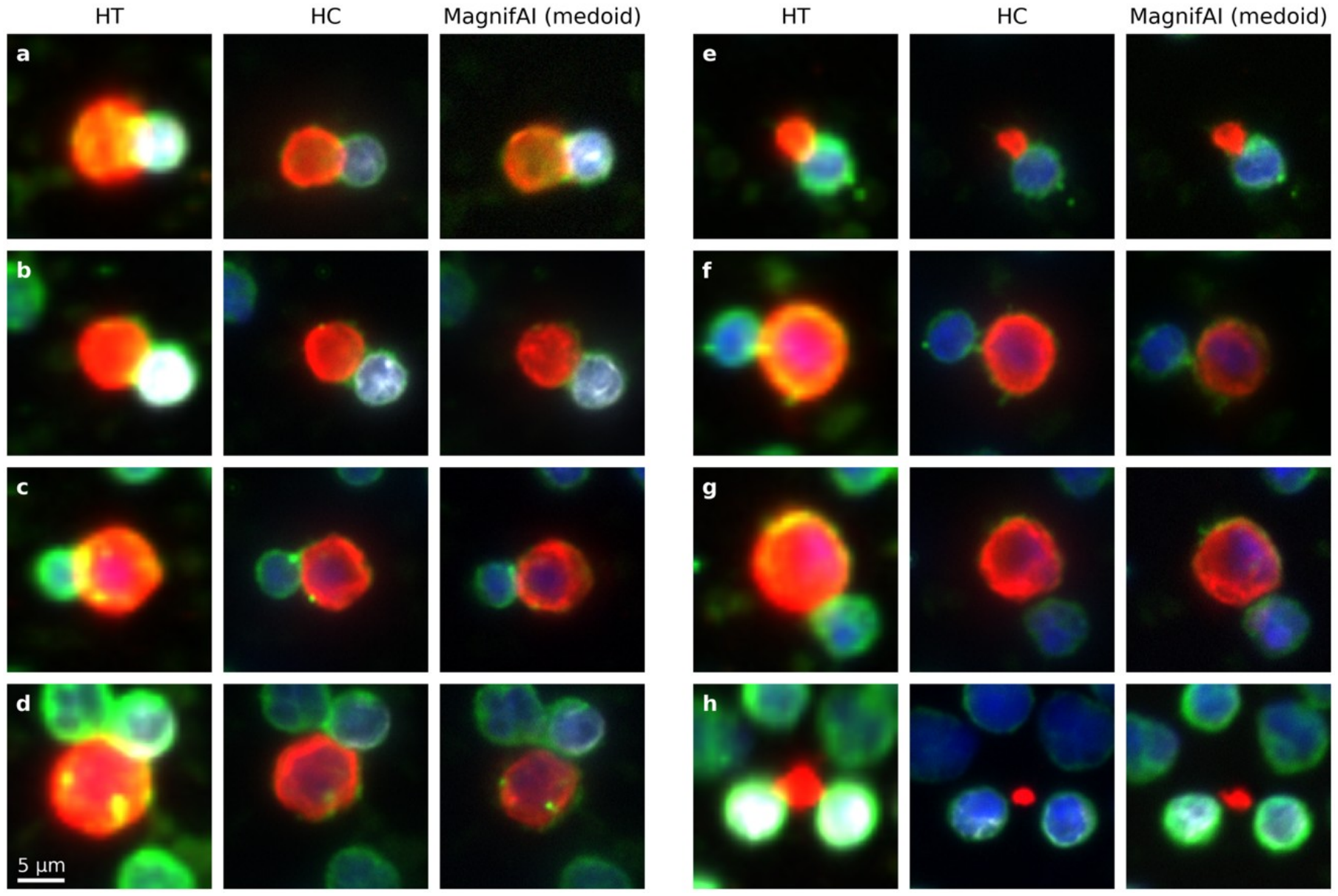
Representative examples of contact/no-contact assessment using matched HT, HC, and medoid images. Each row of three images shows one image crop: the HT image, the true HC image, and the inferred medoid image. Contact-positive examples (contact in both the HC reference and the medoid image) comprise CTC–immune cell contacts (a–d) and an LEV–immune cell contact (e). Panels f–h show apparent contacts in the HT image that were non-contacting in both the HC reference and the medoid image. Composite RGB: red, CK + VIM; green, CD45/CD31 + VIM; blue, DAPI + VIM. HC and medoid images share one display range; the HT image has its own (STAR Methods). Scale bars, 5 µm.

### MC-RMSD of the Inferred Images Correlates with Error

An advantage of the probabilistic approach is that it enables the estimation of uncertainty from the variability among multiple generated images. In this study, uncertainty was quantified using the medoid-centered root mean square deviation (MC-RMSD), which measures the root mean square difference between the generated inferred images and the inferred medoid used as the final reconstruction. If this measure is correlated with error, it can be used to assess the reliability of an inferred HC image or of specific regions within the image. To investigate this relationship, the association between the pixel-wise MC-RMSD and the absolute error between the inferred medoid and the corresponding true HC image was evaluated.

For each sample in the test dataset, the pixel-wise MC-RMSD was computed across the 100 generated inferred images, together with the pixel-wise absolute error between the inferred medoid and the corresponding HC image. The Pearson correlation coefficient was then calculated between the channel-averaged MC-RMSD map and the corresponding channel-averaged absolute error map.

Across the test dataset, the mean Pearson correlation coefficient was 0.809 ± 0.089, indicating a strong positive relationship between MC-RMSD and error. Figure 5 shows representative examples of MC-RMSD maps and the corresponding absolute error maps for eight test samples. The close spatial agreement between the maps demonstrates that regions with greater variability among the generated images generally correspond to regions with larger errors, supporting the use of MC-RMSD as a spatial indicator of reconstruction reliability.

**Figure 5.**
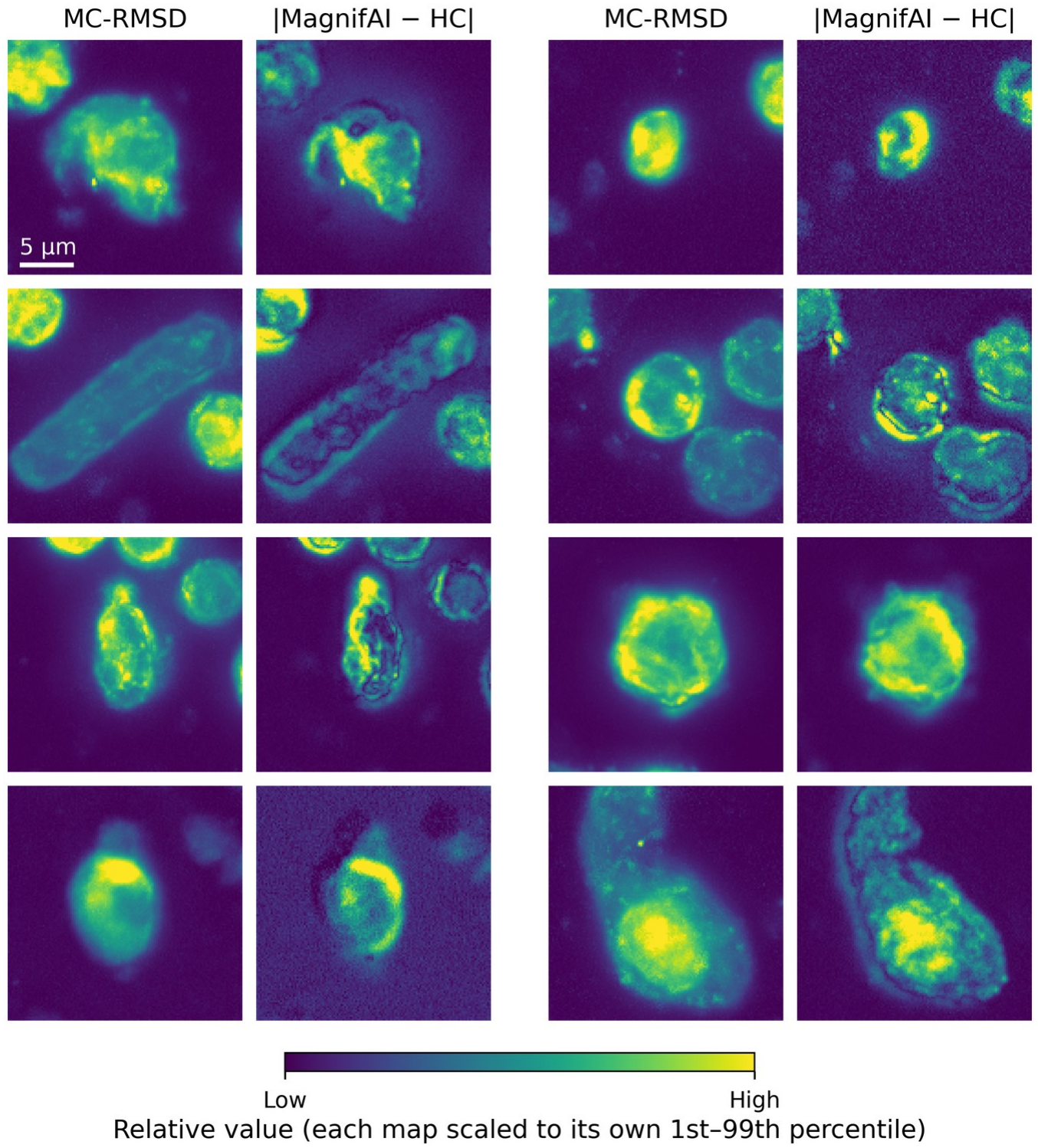
Sample variability (MC-RMSD) locates reconstruction errors. For each of eight test cells, the channel-averaged MC-RMSD of the 100 generated samples (left of each pair) and the channel-averaged absolute difference between the inferred medoid image and the true HC image (right of each pair). Each map is displayed between its own 1st and 99th percentiles, so colors are relative within each map (shared color scale below the panels); absolute MC-RMSD values are shown in Figure 1. Per-image Pearson correlation between the two maps, row by row (left pair, right pair): 0.82, 0.90; 0.78, 0.79; 0.85, 0.93; 0.87, 0.89. Across all test images, r = 0.809 ± 0.089 (mean ± SD, n = 659). Scale bars, 5 µm.

In addition to correlation, uncertainty calibration was evaluated using the empirical coverage of the central 95% predictive interval. For each pixel and channel, the interval was constructed from the distribution of the 100 generated inferred images, and the percentage of ground-truth HC pixel intensities falling within this interval was computed across the test dataset. A perfectly calibrated predictive distribution would achieve a coverage of 95%.

The empirical pixel-wise coverage of the central 95% predictive interval was 83.2%, below the nominal target of 95%.

Because this coverage showed that the generated samples were too narrowly dispersed, we tested whether a single post hoc widening of the predictive intervals restores nominal coverage. For each pixel and channel, the central 95% interval was widened about the sample median by a common factor, which was estimated by five-fold cross-fitting with the test images split by individual, so that each factor was fitted on images from one group of individuals and evaluated on images from other individuals (STAR Methods). The fitted factor was stable across folds (1.73–1.92; 1.83 when fitted on all test images) and raised the held-out coverage from 83.2% to 94.9% (95% CI 92.3–96.5%, bootstrap over individuals), with 93.3–96.9% in the individual channels. Most uncovered values were HC intensities brighter than all 100 samples. Coverage still varied between images after widening: half of the images had a coverage of at least 97.8%, but one in ten had a coverage below 86.2%.

### Performance Is Similar for Individuals Not Seen During Training

To further evaluate generalization to new individuals, the same metrics were computed for the subset of 135 test pairs from the 10 individuals who contributed no image pairs to the training set (STAR Methods). Performance on this subset was similar to that on the full test set. The inferred images improved the PSNR over the HT images by 7.71 dB, compared with 7.76 dB for the full test set, although the absolute PSNR and SSIM were slightly lower for both the HT and the inferred images. Segmentation Dice and the correlation between MC-RMSD and error were also close to the values for the full test set. Coverage of the central 95% interval was 79.8% before and 94.6% after recalibration, compared with 83.2% and 94.9% for the full test set. None of the differences in the per-image metrics was statistically significant.

## DISCUSSION

Flow matching has emerged as a powerful generative framework with applications across science and engineering. Its conditional formulation is particularly well suited for generating samples of a target quantity conditioned on a related observation. The method requires only samples from the corresponding joint distribution for training, and it optimizes a simple regression objective that is straightforward to minimize and monitor. We demonstrated that conditional flow matching can generate synthetic human-customized (HC) immunofluorescence (IF) images from lower-resolution high-throughput (HT) images, thereby eliminating the need to re-image cells of interest. This capability is particularly valuable in applications where re-imaging at high magnification is impractical or infeasible, such as high-throughput clinical liquid biopsy workflows where sample and instrument time constraints preclude systematic high-magnification acquisition, or in retrospective analyses of archived datasets where the original biological sample is no longer available for re-imaging.

Quantitative and rigorous evaluation is essential when applying generative models to scientific problems. We evaluated the proposed method using deterministic image quality metrics, including the mean squared error (MSE), structural similarity index measure (SSIM), and peak signal-to-noise ratio (PSNR), on a large and heterogeneous test set (Table 1). This dataset included cells from multiple cell types, including CTCs, endothelial cells, fibroblasts, megakaryocytes, and WBCs. These metrics quantified the agreement between the generated and true HC images. Across all three metrics, the generated HC images more closely matched the corresponding true HC images than did the original HT images from which they were generated. Performance was similar for test pairs from individuals who contributed no image pairs to the training set; the slightly lower PSNR and SSIM of both the HT and the inferred images in this subset suggest that these cells were harder to image, not that the model generalized less well.

Because the proposed approach is probabilistic, we also evaluated its ability to reproduce the underlying image distributions using the Fréchet Inception Distance (FID)^33^. Specifically, we used the HT images from the test set as input to the conditional flow matching model to generate synthetic HC images, thereby defining a generated joint distribution of paired HT and HC images. The FID between this generated joint distribution and the true joint distribution was 11.4, compared with 39.5 for a reference in which each HC image was replaced by its corresponding HT image, a 3.5-fold reduction. At the level of marginal distributions, the FID between inferred and true HC images was 13.1, compared with 99.5 between HT and true HC images, a 7.6-fold reduction. Because absolute FID values depend on the feature extractor, image preprocessing, and sample size^38,39^, we interpret these values relative to within-study references rather than against thresholds reported for natural-image benchmarks. Together, these probabilistic measures, combined with the deterministic image quality metrics, provide strong evidence that the conditional flow matching model generated HC images whose distribution closely approximated the true distribution.

The deterministic baseline shows why pixel-wise metrics alone are insufficient for this task. Because many HC images are consistent with a single HT image, a network trained with a squared-error loss approximates their conditional mean, which minimizes MSE and maximizes PSNR but averages away fine structure. Accordingly, the baseline matched the inferred images in MSE, SSIM, and PSNR, but its predictions were blurred, contained less high-frequency content than even the HT images, and had a marginal distribution farther from that of the true HC images than the HT images did. The CFM model, in contrast, generates individual samples with HC-like fine structure. Because HFER measures the amount of fine detail rather than its correctness, we interpret it together with the pixel-wise, distributional, and segmentation metrics.

The inferred images also demonstrated utility in two downstream analyses. In particular, they enabled accurate recovery of cell shape and morphology. This capability was evaluated in two ways. First, cell masks generated from the inferred HC images were compared with those generated from the corresponding true HC images. Second, learned shape embeddings (ShapeEmbed) of the cell masks derived from the inferred images were compared with those derived from the corresponding true HC images. In both analyses, the inferred HC images closely matched the true HC images and outperformed the original HT images. The slightly higher recall of the HT masks reflects their size rather than better detection: they were larger than the HC masks in most cells, consistent with the blur and signal bleed-through of low-magnification imaging, which raises recall at the expense of precision, whereas the masks from the inferred images matched the size of the HC masks. These results were consistently observed across a diverse range of cell types, including CTCs, endothelial cells, fibroblasts, megakaryocytes, and WBCs. This capability is particularly valuable in applications where accurate cell morphology is central to downstream classification, such as distinguishing circulating tumor cells from hematopoietic cells, identifying rare cell clusters and interactions, or scoring nuclear and cytoplasmic atypia, all of which depend on well-resolved cell boundaries and shape features that are often degraded at low magnification.

Physical interactions between CTCs and neighboring cells, including CTC–CTC and CTC–immune cell contacts, have emerged as biologically important features associated with metastatic dissemination, immune evasion, and disease progression^5,6^. CTC clusters exhibit greater metastatic potential than individual circulating tumor cells^5^, while direct interactions between CTCs and immune cells have been shown to promote metastatic progression^6^. More recently, immune-marker positive CTCs^13,40^ and large extracellular vesicles (LEVs)^13^, called im-CTCs and im-LEVs, have been identified in patients with advanced cancer, suggesting that physical interactions between tumor-derived cells and immune cells may contribute to phenotypic plasticity within the circulation. Naghdloo et al.^13^ observed direct contacts between WBCs and im-CTCs/LEVs, with immune markers concentrated at regions of cell-cell interaction, supporting membrane transfer, potentially involving trogocytosis, as a candidate mechanism underlying these immune-like phenotypes^13^. Trogocytosis has been described as a mechanism of immune evasion within the tumor microenvironment^41^. Together, these findings highlight the importance of accurately identifying cell-cell contact events in liquid biopsy samples.

Motivated by this, we investigated whether the generated HC images provided a more accurate measure of contact than the HT images from which they were derived. We only considered cases where the cells were identified as being in contact in the HT images. Of the 117 candidate contacts identified at HT, 35 were determined to be non-contacting upon HC review, and only 7 of these were classified as contacts by the inferred images; that is, compared with the original HT assessment, the inferred HC images reduced false-positive contact assignments five-fold. These results demonstrate that inferred HC images can improve discrimination of true contact events while preserving high sensitivity for biologically relevant contacting cells.

A significant advantage of any probabilistic approach is that it allows for computation of statistics, like standard deviation, that can be used to assess uncertainty in each prediction. In the present context this translates to the following question: is there a mechanism by which we can determine whether an inferred image, or regions within an inferred image are close to the underlying true image? A logical answer is that regions where the uncertainty is large are more likely to be further away from the truth. This was verified for the CFM approach described in this study.

### Limitations of the study

Because HT images contain substantially less information than their corresponding HC images, fine structures that are absent from the input must be synthesized based on patterns learned from the training distribution. Consequently, the reported image-quality metrics quantify agreement with the paired HC images but cannot determine whether every reconstructed detail was correctly recovered or plausibly generated. The probabilistic formulation provides a partial indication of reliability: variability among generated samples was strongly associated with reconstruction error, but the central 95% predictive interval achieved only 83.2% empirical coverage, indicating that the predictive distribution was too narrow. The uncertainty maps should therefore be interpreted as relative indicators of potentially unreliable regions rather than calibrated error bounds. The undercoverage reflects a slight underestimation of intensity as well as an under-dispersed ensemble, since most uncovered values were brighter than all generated samples. Widening the intervals by a common factor of about 1.8 restored nominal coverage; because this factor was estimated on test images, it provides a practical recalibration rather than part of the method. Model performance may also depend on the quality and consistency of HT image acquisition, and variations in focus, exposure, staining, or image artifacts could reduce reconstruction accuracy.

The evaluation design further limits the conclusions that can be drawn. Because only one HC image was available for each HT image, the true conditional distribution could not be observed directly; accordingly, the distributional analyses assess population-level agreement rather than the fidelity of the predictive distribution for an individual input. The downstream contact classification measured agreement with expert interpretation of 400× HC images. Although these images provide improved spatial resolution, they do not directly establish membrane contact and may contain ambiguous cases; higher-resolution or orthogonal approaches, such as confocal microscopy, could provide a more definitive reference. Finally, the model was evaluated using data from a single assay. Its generalizability to multiple assays remains to be established. In addition, performance on individuals not represented in the training data was evaluated on 135 test pairs from only 10 individuals, one of whom contributed 72 of these pairs, so this comparison has limited statistical power; a larger cohort of new individuals would strengthen this evaluation.

## RESOURCE AVAILABILITY

### Lead contact

- Requests for further information and resources should be directed to and will be fulfilled by the lead contact, Assad Oberai.

### Materials availability

- This study did not generate new unique reagents.

### Data and code availability

- The paired HT and HC immunofluorescence image data have been deposited at the BloodPAC Data Commons and are publicly available as of the date of publication. Accession numbers are listed in the key resources table.
- All original code, together with the trained model weights, has been deposited at Zenodo under the MIT license and is publicly available at https://doi.org/10.5281/zenodo.24796031 as of the date of publication. The code is also available on GitHub at https://github.com/Ali-Fardisi/MagnifAI.
- Any additional information required to reanalyze the data reported in this paper is available from the lead contact upon request.

## ACKNOWLEDGMENTS

A.F. and A.A.O. acknowledge the support of ARO USA grant W911NF2410401. This work was funded in whole or in part by the Dr. Miriam and Sheldon G. Adelson Medical Research Foundation, the NCI U01CA285013, Breast Cancer Research Foundation BCRF-24-089, and USC Norris Comprehensive Cancer Center (CORE) Support P30CA014089 (P.K.). This work also received institutional support from the USC Michelson Convergent Science Institute in Cancer, Schlegel Family Endowed Fellowship (D.T.), and Vassiliadis Research Fund. The content is solely the responsibility of the authors and does not necessarily represent the official views of the National Institutes of Health.

## AUTHOR CONTRIBUTIONS

Conceptualization, A.F., A.A.O., and P.K.;

methodology, A.F., A.A.O., M.A., and A.H.S.;

software, A.F.;

formal analysis, A.F. and A.H.S.;

investigation, A.H.S., D.T., S.N.S., and A.N.;

data curation, A.N., A.F., and M.A.;

validation, A.F. and A.H.S.;

visualization, A.F. and A.H.S.;

writing—original draft, A.F., S.N.S., A.H.S., and A.A.O.;

writing—review & editing, all authors;

funding acquisition, P.K. and A.A.O.;

resources, P.K. and A.A.O.;

supervision, P.K. and A.A.O.;

project administration, A.A.O. and P.K.

## DECLARATION OF GENERATIVE AI AND AI-ASSISTED TECHNOLOGIES IN THE MANUSCRIPT PREPARATION PROCESS

During the preparation of this work, the authors used ChatGPT (GPT-5.6 Sol, OpenAI) and Claude Opus 5.5 (Anthropic) to edit the text for clarity and to help write and review the analysis, baseline and figure code. The authors reviewed the code, verified the results against the original analyses, and take full responsibility for the content of the publication.

## SUPPLEMENTAL INFORMATION

Document S1. Figures S1 and S2.

## STAR★METHODS

### KEY RESOURCES TABLE

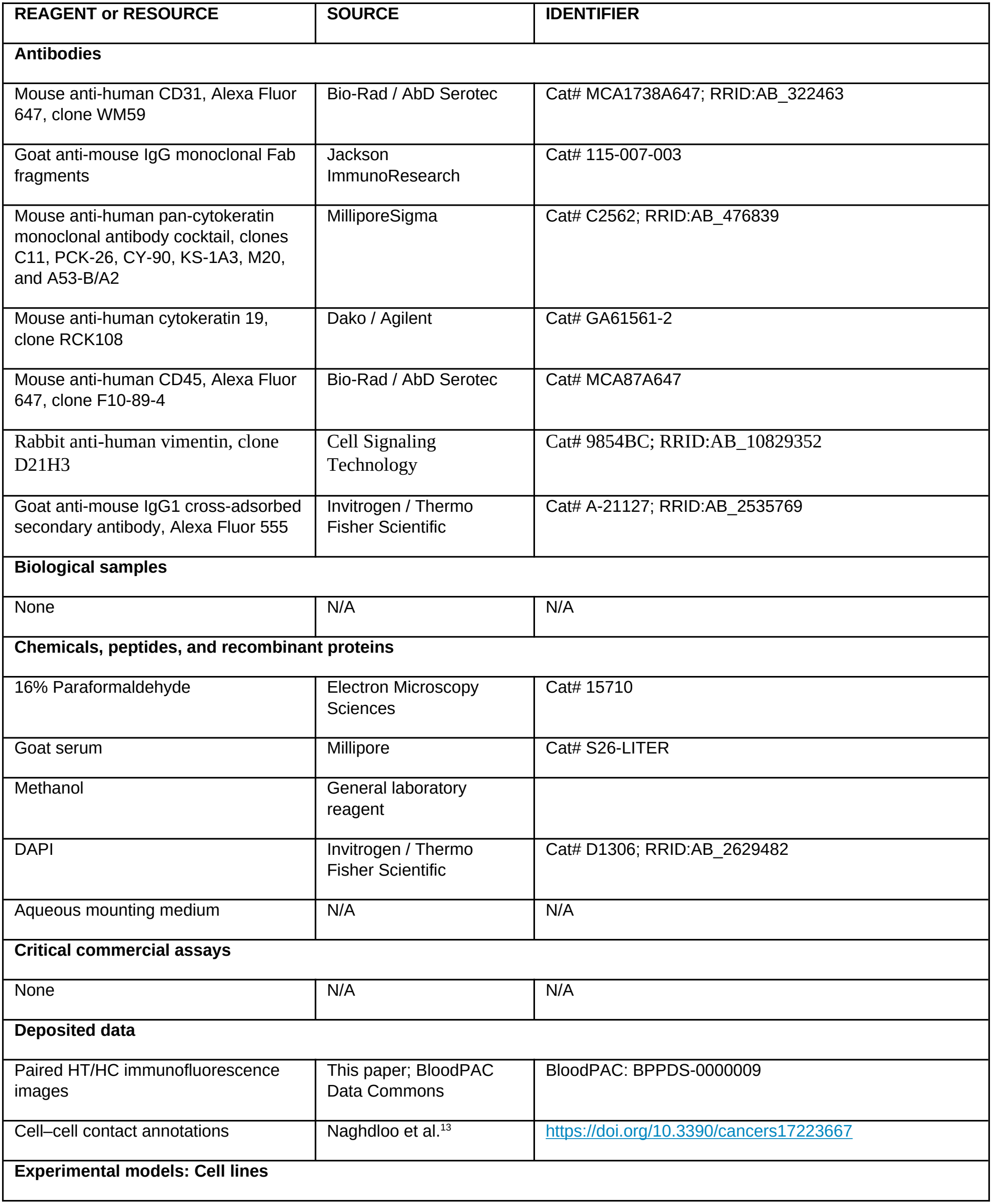
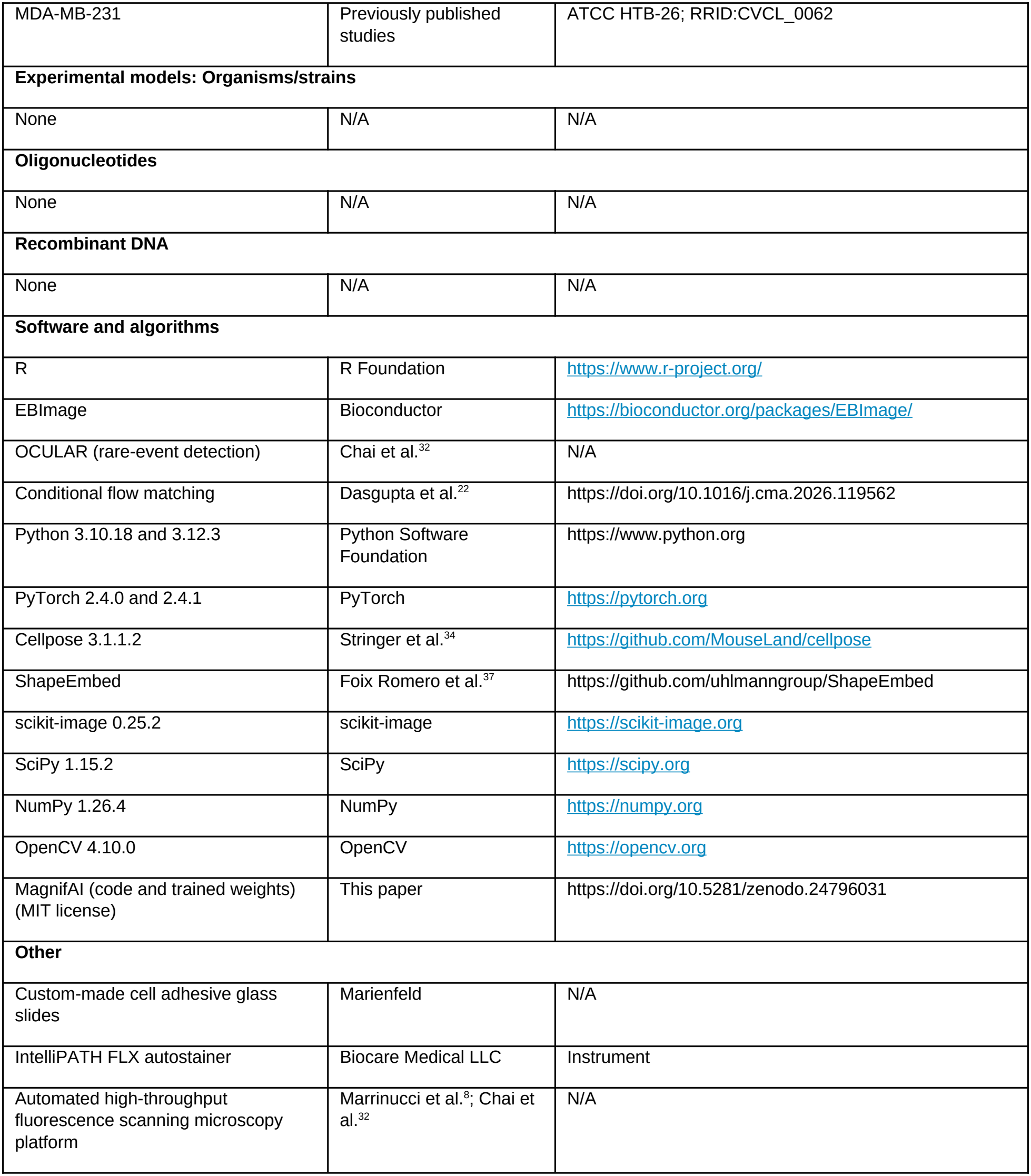

| **REAGENT or RESOURCE** | **SOURCE** | **IDENTIFIER** |
|---|---|---|
| **Antibodies** |  |  |
| Mouse anti-human CD31, Alexa Fluor 647, clone WM59 | Bio-Rad / AbD Serotec | Cat# MCA1738A647; RRID:AB_322463 |
| Goat anti-mouse IgG monoclonal Fab fragments | Jackson ImmunoResearch | Cat# 115-007-003 |
| Mouse anti-human pan-cytokeratin monoclonal antibody cocktail, clones C11, PCK-26, CY-90, KS-1A3, M20, and A53-B/A2 | MilliporeSigma | Cat# C2562; RRID:AB_476839 |
| Mouse anti-human cytokeratin 19, clone RCK108 | Dako / Agilent | Cat# GA61561-2 |
| Mouse anti-human CD45, Alexa Fluor 647, clone F10-89-4 | Bio-Rad / AbD Serotec | Cat# MCA87A647 |
| Rabbit anti-human vimentin, clone D21H3 | Cell Signaling Technology | Cat# 9854BC; RRID:AB_10829352 |
| Goat anti-mouse IgG1 cross-adsorbed secondary antibody, Alexa Fluor 555 | Invitrogen / Thermo Fisher Scientific | Cat# A-21127; RRID:AB_2535769 |
| **Biological samples** |  |  |
| None | N/A | N/A |
| **Chemicals, peptides, and recombinant proteins** |  |  |
| 16% Paraformaldehyde | Electron Microscopy Sciences | Cat# 15710 |
| Goat serum | Millipore | Cat# S26-LITER |
| Methanol | General laboratory reagent |  |
| DAPI | Invitrogen / Thermo Fisher Scientific | Cat# D1306; RRID:AB_2629482 |
| Aqueous mounting medium | N/A | N/A |
| **Critical commercial assays** |  |  |
| None | N/A | N/A |
| **Deposited data** |  |  |
| Paired HT/HC immunofluorescence images | This paper; BloodPAC Data Commons | BloodPAC: BPPDS-0000009 |
| Cell–cell contact annotations | Naghdloo et al.<sup>13</sup> | https://doi.org/10.3390/cancers17223667 |
| **Experimental models: Cell lines** |  |  |
| MDA-MB-231 | Previously published studies | ATCC HTB-26; RRID:CVCL_0062 |
| **Experimental models: Organisms/strains** |  |  |
| None | N/A | N/A |
| **Oligonucleotides** |  |  |
| None | N/A | N/A |
| **Recombinant DNA** |  |  |
| None | N/A | N/A |
| **Software and algorithms** |  |  |
| R | R Foundation | https://www.r-project.org/ |
| EBImage | Bioconductor | https://bioconductor.org/packages/EBImage/ |
| OCULAR (rare-event detection) | Chai et al.<sup>32</sup> | N/A |
| Conditional flow matching | Dasgupta et al.<sup>22</sup> | https://doi.org/10.1016/j.cma.2026.119562 |
| Python 3.10.18 and 3.12.3 | Python Software Foundation | https://www.python.org |
| PyTorch 2.4.0 and 2.4.1 | PyTorch | https://pytorch.org |
| Cellpose 3.1.1.2 | Stringer et al.<sup>34</sup> | https://github.com/MouseLand/cellpose |
| ShapeEmbed | Foix Romero et al.<sup>37</sup> | https://github.com/uhlmanngroup/ShapeEmbed |
| scikit-image 0.25.2 | scikit-image | https://scikit-image.org |
| SciPy 1.15.2 | SciPy | https://scipy.org |
| NumPy 1.26.4 | NumPy | https://numpy.org |
| OpenCV 4.10.0 | OpenCV | https://opencv.org |
| MagnifAI (code and trained weights) (MIT license) | This paper | https://doi.org/10.5281/zenodo.24796031 |
| **Other** |  |  |
| Custom-made cell adhesive glass slides | Marienfeld | N/A |
| IntelliPATH FLX autostainer | Biocare Medical LLC | Instrument |
| Automated high-throughput fluorescence scanning microscopy platform | Marrinucci et al.<sup>8</sup>; Chai et al.<sup>32</sup> | N/A |

### EXPERIMENTAL MODEL AND STUDY PARTICIPANT DETAILS

The imaging dataset analyzed in this study was generated from de-identified peripheral blood specimens from patients with ovarian, breast, bladder, head and neck, lung, colorectal, pancreatic, and prostate cancer, as well as osteosarcoma, multiple myeloma, retinoblastoma, uveal melanoma, and upper tract urothelial carcinoma; from patients with leptomeningeal disease secondary to breast cancer, post-acute COVID-19 syndrome, or myocardial infarction; and from healthy donors, including one healthy donor sample spiked with cultured MDA-MB-231 breast cancer cells (female), totaling 999 samples from 798 individuals. Two of these samples were tissue touch preparations^42^ rather than peripheral blood; they contributed 2 of the 25,000 image pairs, both in the training split. This study involved secondary analysis of previously generated microscopy images from published studies^9,13,27–32,40,43–59^. The existing imaging dataset was provided by the Convergent Science Institute in Cancer at the University of Southern California. Original sample collection was conducted under institutional review board–approved protocols with informed consent, as described in the cited source studies. The present work was limited to analysis of existing images and involved no participant recruitment or collection or handling of biological specimens. Sex, gender, age, and ancestry were not available for this secondary analysis, so their influence on model performance could not be assessed; this limits the generalizability of the findings.

## METHOD DETAILS

### Sample processing and imaging

Peripheral blood samples were processed within 48 hours of collection according to an established standard operating procedure for the enrichment-free liquid biopsy workflow^8,60^. Briefly, red blood cells were lysed and the resulting nucleated cell fraction was plated as a monolayer of approximately three million cells per slide prior to cryobanking. Slides were stained with the Landscape immunofluorescence (IF) protocol, a validated four-color assay comprising DAPI (nuclear DNA), a pan-cytokeratin antibody cocktail (epithelial markers), vimentin (mesenchymal markers), and a combined CD45/CD31 channel (leukocyte and endothelial markers)^32,43^. Stained slides were scanned by automated high-throughput fluorescence scanning microscopy (autoscan) at 100× magnification, with focus and exposure parameters determined at predefined locations across the slide and interpolated globally, generating whole-slide high-throughput (HT) images. Candidate rare cells were identified from the HT images using established rare-event screening workflows (OCULAR or, for older samples, an earlier threshold-based method)^8,32,43^. The coordinates of these candidate events were used to guide targeted re-imaging at 400× magnification, during which focus and exposure were manually adjusted for each event by a trained operator, generating human-customized (HC) images.

#### Dataset preparation and preprocessing

The dataset consists of 25,000 pairs of HT and HC images. All images were cropped around the central cell, giving 128 × 128 pixel HC images and 37 × 37 pixel HT images. To match the HC images, the HT images were then interpolated onto a 128 × 128 pixel grid with bilinear interpolation as implemented in OpenCV (v4.10.0; cv2.resize with INTER_LINEAR)^61^, applied to each image independently and to all channels at once, keeping the original 16-bit intensity range. Bilinear interpolation computes each output pixel as a distance-weighted average of the four nearest input pixels^62^. It gives a smooth, size-matched version of each HT image without adding high-frequency information, so recovering fine cellular detail is left to the model. For training, sampling, and evaluation, the intensities of both HT and HC images were divided by 65,535 to scale them to [0, 1]; no other normalization was applied. In Figures 2–4, the HC and medoid images of each cell or crop were displayed with one shared intensity range, from 0 to the 99.9th percentile of the two images; the HT image was displayed with its own range.

#### Conditional Flow Matching

Paired high-throughput (HT) and customized high-resolution (HC) microscopy images were organized as samples (*X*, *Y*)∼ *ρ*_*XY*_ (*x*, *y*), where *x* denotes the HC image and *y* the corresponding HT image. The goal of the model was to learn to sample from the conditional distribution *ρ*_*X* | *Y*_ (*x* ∣ *y*), enabling the generation of multiple plausible HC samples conditioned on a single HT image.

Conditional flow matching (CFM) is used to learn a transport map from a simple source distribution *ρ*_*Z*_ (*z*) to the target conditional distribution *ρ*_*X* | *Y*_ (*x* ∣ *y*). In this work, the source distribution was chosen as a standard multivariate Gaussian distribution, *Z* ∼ *N* (0, *I*), which can be sampled efficiently during training and inference.

In CFM, for a conditioning observation *y*, samples are drawn from the source distribution and each sample is used as an initial condition for the variable *x*_*t*_, which is evolved by integrating the system of ODEs

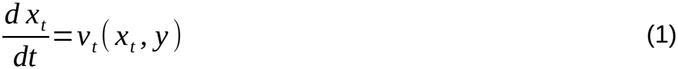

The velocity vector is selected such that the collection of samples at *t* = 1, denoted by *x*_1_ are samples from the desired conditional distribution.

The velocity field is approximated by a U-Net (denoted by *b*_*t*_) whose inputs are *x*_*t*_, *t*, and *y*. The weights of the network are determined by minimizing the loss function

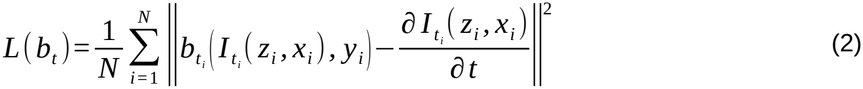

In the equation above, (*x*_*i*_, *y*_*i*_) denotes paired samples from the training data set, *z*_*i*_ denotes samples from the Gaussian source density, and *t*_*i*_ denotes samples of time sampled from a uniform distribution between 0 and 1. Further, the linear interpolant *I* _*t*_ (*z*, *x*) is defined as

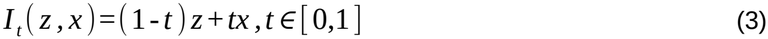

Which then implies that

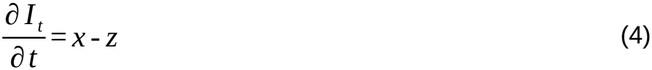

The minimizer of this regression problem corresponds to the desired velocity field. In practice, model parameters were optimized with AdamW until convergence, using the mini-batch estimate of Equation 2 at each iteration.

Integration in time during inference was performed with the adaptive fifth-order Dormand–Prince method^63^ with an embedded fourth-order error estimate (SciPy solve_ivp, method RK45), using an absolute tolerance of 10^−6^ and a relative tolerance of 10^−3^. For each HT image, 100 posterior samples were generated.

To obtain a single representative prediction for downstream analysis, the posterior samples were summarized using the medoid rather than the arithmetic mean. Let {*x*^(1)^, …, *x*^(*K*)^} denote the *K* generated posterior samples. The medoid was defined as

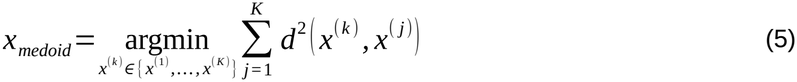

where *d* (⋅, ⋅) denotes the root mean square deviation (RMSD) between two images. Because the medoid is one of the generated posterior samples, it preserves realistic image characteristics while avoiding the blurring that can arise from averaging multiple samples.

## QUANTIFICATION AND STATISTICAL ANALYSIS

### Software

Model training and sampling (the CFM model and the deterministic baseline) were run in Python 3.12.3 with PyTorch 2.4.1 (CUDA 11.8), torchvision 0.19.1, NumPy 2.1.1, and SciPy 1.14.1. Segmentation, shape embedding, and all evaluation analyses were run in Python 3.10.18 with PyTorch 2.4.0 (CUDA 11.8, cuDNN 9.1.0), torchvision 0.19.0, NumPy 1.26.4, SciPy 1.15.2, scikit-image 0.25.2, pandas 2.3.1, h5py 3.12.1, and Cellpose 3.1.1.2. Image quality metrics (MSE, SSIM, PSNR) were computed with scikit-image 0.25.2. FID was computed using 2048-dimensional pooled features from the torchvision Inception-V3 network, with the matrix square root evaluated using SciPy. Cell segmentation masks were generated with Cellpose using a custom-trained cyto3 model^34–36^. Shape embeddings were obtained with the official ShapeEmbed implementation (described below).

### Details of the velocity network

The conditional flow matching model used a convolutional U-Net architecture to parameterize the time-dependent velocity field, following the architecture used for image-based problems used by Dasgupta et al.^22^. The input to the network comprises the scalar valued time, the noisy image *x*_*t*_ and the conditioning image *y*. The latter were combined along the channel axis prior to the first convolutional layer. The model follows a multi-resolution encoder–decoder design: spatial features are successively downsampled to form a compact representation and then upsampled back to the original image resolution, with skip connections transferring fine-scale information between corresponding encoder and decoder levels.

Temporal information was represented using learned embeddings of *t* which were supplied to the residual blocks throughout the network through scale-and-shift modulation. The U-Net used two residual blocks at each resolution, 128 base feature channels, and channel multipliers of [1, 1, 2, 3, 4]. Self-attention was applied at the 16-pixel resolution level to support interactions across spatially separated image regions. After the lowest-resolution bottleneck layer, the decoder combined upsampled features with encoder skip features and produced the final velocity estimate through a convolutional output layer with the same number of channels as the target HC image.

The network was trained with the AdamW optimizer using a batch size of 100 and a learning rate of 0.0001. An exponential moving average of the model weights was maintained during optimization using a coefficient of 0.999. The generated samples analyzed in this study were obtained from the checkpoint saved after 40,000 training iterations. For additional details, the reader is referred to Dasgupta et al.^22^. As in that work, the iteration was chosen as the point at which the flow-matching loss (Equation 2) evaluated on the held-out test pairs stopped decreasing.

### Deterministic baseline

A network with the same U-Net architecture as the velocity network was trained to predict the HC image directly from the HT image. The network received the same eight-channel input as the velocity network (four HT channels and four channels for the intermediate state of the flow), with the latter set to zero, and the time input was fixed at t = 0, so that the time embedding acts as a constant learned bias. It was trained on the same 24,000 training pairs with the same preprocessing and a mean-squared-error loss, using AdamW (learning rate 10^−4^, β = (0.9, 0.999), no weight decay), a batch size of 100, and an exponential moving average of the weights (decay 0.999); the averaged weights were used for prediction. The number of training iterations was chosen without test data: the network was first trained on the first 23,000 training pairs while the mean squared error on the remaining 1,000 training pairs was evaluated every 500 iterations; this validation error was lowest at 4,000 iterations and increased thereafter, and training was stopped after 10,000 iterations without improvement. The final baseline was then trained on all 24,000 training pairs for 4,000 iterations. Predictions were clipped to [0, 1] and evaluated with the same metrics and settings as the medoid images.

### Dataset, splits, and definition of n

The full dataset comprised 25,000 paired HT and HC image crops derived from 999 samples collected from 798 individuals. Image pairs were partitioned into a training split of n = 24,000 pairs and a held-out evaluation split of n = 1,000 pairs. The partition is a fixed index split in the analysis code, not a random draw. The split was made at the level of image pairs, so image pairs from the same individual can appear in both splits. Based on the patient identifiers in the slide records, 524 of the 659 retained test pairs came from 48 individuals who also contributed training pairs, and 135 came from 10 individuals who contributed none; the latter subset was used to evaluate performance on individuals not seen during training. Differences in the per-image metrics between the two subsets were assessed with a cluster bootstrap that resamples individuals within each subset (2,000 resamples).

Of the 1,000 evaluation pairs, n = 659 were retained for all quantitative analyses after low-quality images were removed by manual inspection of the HC images. This was done independently of, and prior to, the present analysis. All test-set images are 128 × 128 pixels with four immunofluorescence channels (DAPI, CK, CD45/CD31, VIM), stored as 16-bit unsigned integers. HT crops were acquired at 37 × 37 pixels and interpolated to 128 × 128 pixels to match the HC crops.

Unless stated otherwise, n refers to the number of retained paired HT/HC image crops in the test set (n = 659), and each image pair contributes one observation to the reported summary statistics.

For the cell–cell contact analysis, n refers to the number of 128 × 128 pixel image crops (n = 117), each containing at least one candidate pair of cells identified as being in physical contact in the HT image.

For per-pixel analyses, the unit of observation is stated explicitly in the relevant subsection below.

### Posterior sampling and summary statistics of the generative model

For each of the 659 retained HT images, 100 posterior HC samples were generated by integrating the ODE in Equation 1 from *t* = 0 to *t* = 1 with the adaptive Runge–Kutta method described above, using the model checkpoint at iteration 40,000.

The medoid image, used as the single representative prediction in all analyses except the cell–cell contact classification (see below), was selected from the full set of 100 samples as the minimizer of the sum of squared distances to all other generated samples (Equation 5). The medoid, rather than the pixel-wise mean, was used for all downstream comparisons to avoid the blurring introduced by averaging.

### Image quality metrics

MSE, SSIM, and PSNR were computed between (i) the true HC image and the inferred medoid image and (ii) the true HC image and the corresponding HT image, for every retained image pair in the test set. MSE and PSNR were computed on the full four-channel array; SSIM was computed independently on each of the four channels and averaged, using the scikit-image defaults (7 × 7 uniform window, *K* 1 = 0.01, *K* 2 = 0.03). For each image pair, the data range supplied to SSIM and PSNR was set to the observed intensity range of that pair’s true HC image (max − min) rather than to a fixed value of 1, and was replaced by 1 in the degenerate case of a constant reference image. Center and dispersion are reported as the mean and the population standard deviation across the test image pairs, and these values are given in Table 1.

### Distributional metrics

FID was computed between distributions of 2048-dimensional Inception-V3 features. Prior to feature extraction, four-channel images were mapped to RGB by the composite convention used throughout the paper (R = CK + VIM, G = CD45 + VIM, B = DAPI + VIM, clipped to [0, 1]), bilinearly resized to 299 × 299, and normalized with the ImageNet channel means and standard deviations. Gaussian statistics were fitted to each feature set, the covariances were regularized by adding 1 × 10^−6^ for numerical stability, and the Fréchet distance was evaluated with SciPy’s matrix square root, retaining the real part.

Because only one true HC image was available per HT image, the conditional FID could not be estimated. FID was therefore computed (i) between the marginal distributions of true HC and generated HC images, with the true HC versus HT distribution as the reference, and (ii) between the true joint distribution of paired HT/HC images and the joint distribution of paired HT/generated HC images, with the HT/HT joint distribution as the reference. Joint distributions were represented by horizontally concatenating the HT and HC composite RGB images of each pair into a single canvas before feature extraction. For both comparisons, one randomly chosen generated sample per test image was used rather than the medoid, so that the generated distributions reflect draws from the learned posterior rather than a summary of it. For the deterministic baseline, its single prediction per test image was used in both comparisons. Each distribution comprised n = 659 images. Because FID is positively biased and this bias decreases with sample size ^38^, and both distributions in every comparison contain the same number of images (n = 659), the reported values are comparable to one another but not to FID values reported elsewhere.

### High-frequency energy ratio and power spectra

Sharpness was quantified in the Fourier domain. For each image and channel, the mean was subtracted, a two-dimensional Hann window was applied, and the power spectrum was computed with the discrete Fourier transform. The high-frequency fraction is the power at radial spatial frequencies above the Nyquist frequency of the HT acquisition, 1/(2 × 0.59 µm) = 0.85 cycles/µm (0.144 cycles per pixel on the 0.17-µm pixel grid of the 128 × 128 images), divided by the total power. The HFER of an image is its high-frequency fraction divided by that of the paired true HC image, computed per channel; because it is a ratio of fractions of total power, it does not depend on overall image brightness. HFER values were summarized as geometric means over channels (per image) and over images and channels (overall). For radially averaged power spectra, each windowed spectrum was normalized to unit total power and averaged within rings of integer radius (in units of 1/128 cycles per pixel); the ring averages were averaged over the 659 test images and divided by the corresponding HC spectrum. HT images were analyzed after bilinear upsampling to 128 × 128 pixels, and all predictions were clipped to [0, 1]. An HFER of 1 indicates the same high-frequency content as the HC image, and values below 1 indicate blurring. Values above 1 indicate more high-frequency content than the HC image, for example from noise or from sharp detail that is not present in the HC image. Per image, the HFER of the inferred medoid images had a median of 0.87 (interquartile range 0.57–1.33), and 72.8% were within a factor of two of 1, compared with none of the HT images, deterministic-baseline predictions, or pixel-wise means of the 100 samples (HFER of the means, 0.026; Figure S1c). The radially averaged power spectrum of the inferred images remained close to that of the HC images up to the sampling limit, whereas that of the deterministic baseline was one to more than three orders of magnitude lower above the HT Nyquist frequency (Figure S1b).

### Segmentation agreement

Cell masks were generated independently from the HT, inferred medoid, and true HC composite RGB images using the same custom-trained Cellpose model and identical settings. Masks were compared at the pixel level, using the foreground (all cells) of each mask. Using the masks derived from the true HC images as references, we calculated the Dice similarity coefficient, precision, and recall for both the inferred-image and HT-image masks. Each metric was then averaged across all 659 test image pairs. Mask size was compared as the ratio of the foreground area of each predicted mask to that of the HC mask (Figure S2).

### Shape embedding and morphometrics

Cell shapes were compared with the official ShapeEmbed implementation^37^, used without modification. In each Cellpose mask, the central cell (the cell under the central pixel, or the nearest cell within 8 pixels) was selected, its holes were filled, and its outline was converted to the 64-point distance-matrix input of ShapeEmbed. ShapeEmbed was trained only on cells from the 24,000 training HC images: all 28,995 cells that did not touch the crop border and had an area of at least 20 pixels, split 80/20 into training and validation sets. It was trained with the authors’ published settings (latent dimension 128, 100 epochs) and three random seeds, and the encoder mean of each cell was used as its embedding.

For each test image, the embedding of the central cell from the HT or inferred image was compared with the embeddings of the HC central cells of all test images by cosine similarity, and the rank of its own HC cell was recorded (rank 1: its own HC cell is the most similar). The median rank and the fraction of images with rank ≤ 5 were averaged over the three seeds. One of the 659 images had no central cell in the HC mask and was excluded; images without a central cell in the predicted mask (HT, 20; inferred, 6) were excluded from the ranks and are reported separately.

### Cell–cell contact classification

Contact annotations were derived from the publicly available dataset of Naghdloo et al. ^13^. Of 117 image crops classified as containing at least one contacting cell pair in the HT image, blinded manual review of the matched 400× HC images by a trained biologist established 82 contact-positive and 35 contact-negative events; these annotations served as the reference standard. The biologist was blinded to the inferred images and to the HT-based classification. The same blinded assessment procedure was applied to the inferred medoid images. None of the 117 crops overlapped with the training or test sets. For this analysis, the medoid of the 100 samples of each crop was selected as the minimizer of the sum of (unsquared) distances to the other samples; for the 659 test images, this rule and the rule of Equation 5 select the same sample in 85% of cases.

Classification performance was quantified as accuracy, balanced accuracy, sensitivity (recall), specificity, false-positive rate, false-negative rate, precision (positive predictive value), negative predictive value, and F1 score, all computed from the 2 × 2 confusion matrix. Because each crop yields a single binary classification, these are point estimates over n = 117 crops; 95% confidence intervals for proportions were computed with the Wilson score method.

### Uncertainty quantification and calibration

The association between predicted uncertainty and realized error was assessed per test image. For each image, the MC-RMSD map computed from the 100 samples was averaged across the four channels, the absolute error map |inferred medoid − true HC| was averaged across the four channels, and a Pearson correlation coefficient was computed between the two maps across all 128 × 128 = 16,384 pixels using SciPy. Non-finite pixels were excluded and images for which either map was constant were assigned a missing value.

Across the n = 659 test images, the per-image Pearson coefficient was 0.809 ± 0.089 (mean ± sample standard deviation). The p-value returned alongside each coefficient was numerically zero for all 659 images; the correlation is presented as a descriptive measure of spatial association between predicted uncertainty and realized error, and the reported dispersion describes the spread of that association across test images.

For the probabilistic evaluation, empirical coverage was computed using the 100 generated inferred HC images for each test case. For each pixel and channel, the central 95% predictive interval was defined by the 2.5th and 97.5th percentiles of the 100 generated samples, and coverage was calculated as the fraction of true HC pixel intensities falling within this interval. Coverage was evaluated over all pixels and test cases for each channel separately, where n = 659 * 128 * 128 = 10,797,056 pixels values per channel, and then pooled across all four channels, giving n = 43,188,224 pixel-channel values overall. These analyses were performed on the filtered held-out test set using Python with NumPy and h5py.

For post hoc recalibration, the central 95% interval of each pixel and channel was widened about its sample median m by a common factor c: each interval limit q was replaced by m + c(q − m), so that c = 1 gives the original interval. To avoid fitting and evaluating c on the same images, the test images were split by individual into five folds. For each fold, c was set to the smallest value that gave at least 95% coverage on the other four folds and was then applied to the held-out fold. Coverage was pooled over the five held-out folds, and its 95% confidence interval was obtained by resampling individuals (2,000 bootstrap resamples) with the fitted factors kept fixed.

