## Supplementary material for "Probabilistic inference of high-magnification single-cell images for liquid biopsy microscopy with generative conditional flow matching": Document S1. Figures S1 and S2

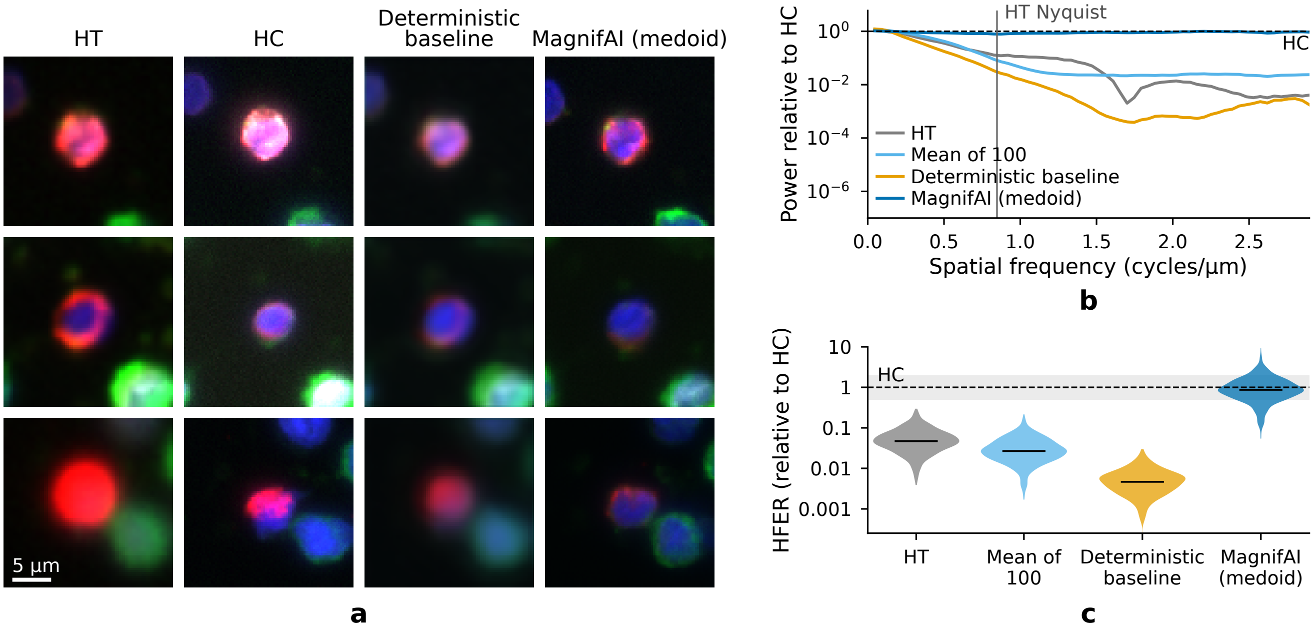


**Figure S1. The deterministic baseline loses the high-frequency detail that MagnifAI retains. Related to Table 1.**

(a) Three test cells. Columns, left to right:

- the HT input;
- the true HC image;
- the prediction of the deterministic baseline (same architecture and training data as MagnifAI, trained with a mean-squared-error loss);
- the MagnifAI prediction (medoid of 100 samples).

Composite RGB: red, CK + VIM; green, CD45/CD31 + VIM; blue, DAPI + VIM. The cells are the three test cases, from different individuals, closest to the median PSNR of both methods and to the median HFER of MagnifAI. In each row, the HC, deterministic-baseline and MagnifAI images share one display range (0 to the 99.9th percentile of the three images); HT images have their own range.

(b) Radially averaged power spectrum of each method divided by that of the true HC images.

- Averaged over the $n = 659$ test images; geometric mean over the four channels.
- Dashed line, HC (ratio 1). Vertical line, Nyquist frequency of the HT acquisition (0.85 cycles/µm).
- "Mean of 100" is the pixel-wise mean of the 100 MagnifAI samples.

(c) Per-image high-frequency energy ratio (HFER): the fraction of spectral power above the HT Nyquist frequency, relative to the paired HC image, as a geometric mean over channels.

- $n = 659$ images per method. Violins show the distribution on a log scale.
- Horizontal lines, medians. Dashed line, HC. Grey band, within a factor of two of HC.

Scale bars, 5 µm.

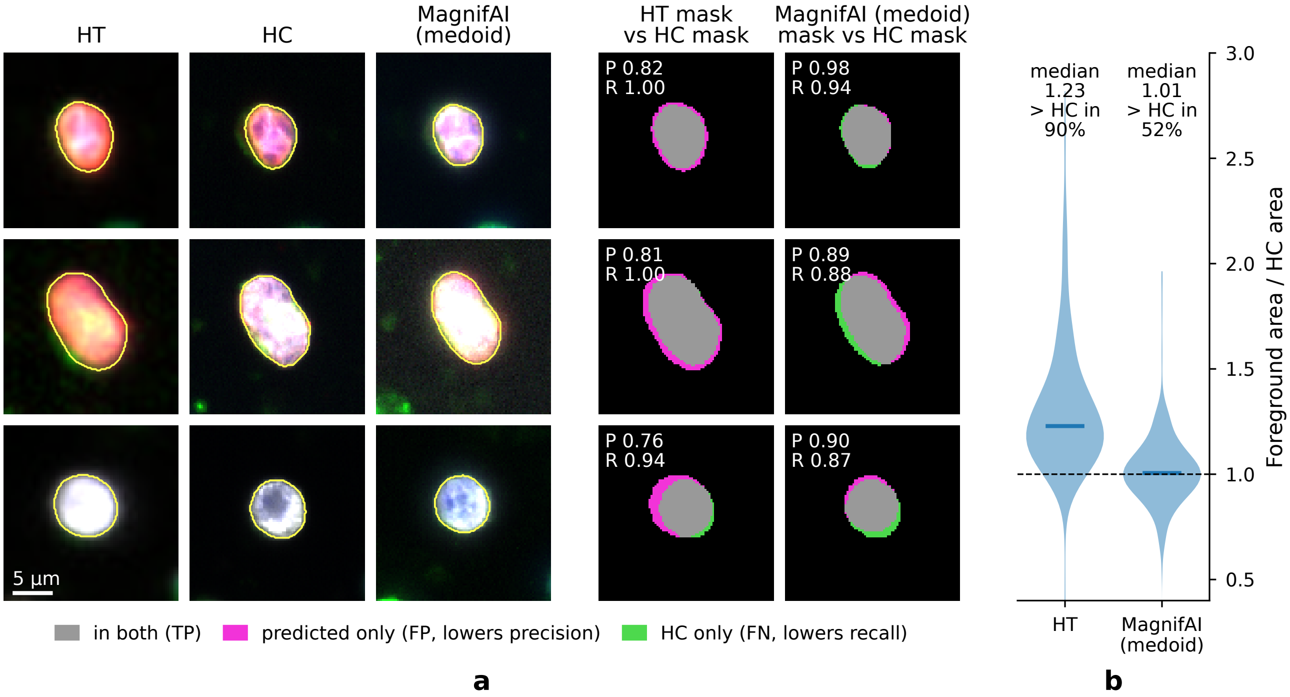


**Figure S2. Segmentation masks from HT images are larger than those from HC images, which explains their high recall and low precision. Related to Table 2.**

(a) Three representative test cells: a single cell in all three masks, with an HT-to-HC mask-area ratio close to the median of the test set.

- Columns, left to right:
  - the HT, HC and MagnifAI (medoid) RGB composites (red, CK + VIM; green, CD45/CD31 + VIM; blue, DAPI + VIM), with the outline of the Cellpose mask in yellow;
  - the pixel-wise comparison of the HT mask with the HC mask;
  - the pixel-wise comparison of the MagnifAI (medoid) mask with the HC mask.
- Comparison colors:
  - grey, foreground in both masks;
  - magenta, foreground only in the predicted mask (false positives);
  - green, foreground only in the HC mask (false negatives).
- P and R are the pixel-level precision and recall of that image, with the HC mask as reference.
- Each composite is displayed between 0 and the 99.9th percentile of its own four channels.

(b) Mask area ratio (foreground area of the predicted mask divided by that of the HC mask) for HT and MagnifAI (medoid), for all test images (n = 659).

- Horizontal lines, medians: 1.23 for HT and 1.01 for MagnifAI (medoid). Dashed line, ratio of 1 (same area as the HC mask).
- "> HC in": the percentage of images in which the mask was larger than the HC mask (90% for HT; 52% for MagnifAI (medoid)).

Scale bars, 5 µm.
